# Multiscale reorganization of functional brain geometry and dynamics under psilocybin

**DOI:** 10.64898/2026.12.11.773181

**Authors:** Zhen Xuen Brandon Low, Paul Liknaitzky, Sandy R Shultz, Andre Peterson, Zhibin Chen, Adeel Razi, Terence J. O’Brien, Meng Law, Benjamin Sinclair

## Abstract

The neurobiological mechanisms underlying psilocybin’s effects remain debated, with prominent neurodynamic accounts emphasizing globally increased brain entropy. Here, using an active-controlled (methylphenidate), within-subject resting-state fMRI design, we apply manifold- and geometry-based analyses to provide a multiscale account of psilocybin’s effects on brain dynamics. At the global scale, brain dynamics became simpler and more stable, with reduced effective dimensionality of the dynamical manifold, fewer transitions between recurrent states, lower state-occupancy entropy, and increased functional integration. This global simplification was accompanied by a scale-dependent dissociation in spatial complexity: local (vertex-level) complexity increased relative to drug-free baseline, and relative to methylphenidate after global signal regression, whereas macro-scale (network-level) complexity was lower than under methylphenidate. The dimensional collapse phenotype was replicated in an independent N,N-dimethyltryptamine (DMT) cohort but was not observed under lysergic acid diethylamide (LSD), which increased spatial complexity without reducing dimensionality, suggesting differences between tryptamine and ergoline dynamics, although direct cross-cohort contrasts were not significant. Three weeks after dosing, networks were more closely aligned with the global brain state than at baseline. These findings suggest that psilocybin does not simply increase disorder, but drives a scale-dependent reorganization of brain geometry into a globally simpler, more stable, yet locally richer dynamical regime.

## Introduction

Classical serotonergic psychedelics such as psilocybin are being used both to probe the neural basis of consciousness and to treat psychiatric illness (Carhart-Harris et al., 2021; Goodwin et al., 2022). A decade of neuroimaging has established that these drugs reorganize large-scale brain activity, weakening the canonical systems that support self-representation, sensory integration, and attention (Carhart-Harris et al., 2016; Preller et al., 2018; Timmermann et al., 2023). What this reorganisation actually consists of, however, remains contested.

The dominant account is the entropic brain hypothesis, which holds that psychedelics push cortical dynamics toward disorder, increasing entropy and complexity, widening the repertoire of visited states, and loosening the grip of stable attractors (Carhart-Harris et al., 2014). On its terms, a psychedelic should leave the brain occupying a larger, higher-dimensional dynamical space, and this account is supported by reports of elevated signal entropy, increased fractal dimension, and greater metastability under lysergic acid diethylamide (LSD) and psilocybin (Herzog et al., 2023; Lord et al., 2019; Siegel et al., 2024; Varley et al., 2020). A second body of work points the other way. Psilocybin increases global functional connectivity, reduces modular segregation, and contracts the brain’s principal functional gradient, all signatures of greater integration and a flatter, not richer, hierarchy (Daws et al., 2022; Girn et al., 2022; Tagliazucchi et al., 2016). A single drug is thus described as more disordered and more integrated, and the two descriptions have been hard to reconcile within one measurement.

Recent complexity-science work suggests the conflict may be a question of scale rather than a genuine contradiction, where global and local dynamics may move in opposite directions at once (Girn et al., 2023; Piccinini et al., 2025). Consistent with this, a recent analysis reported that psilocybin, LSD, and N,N-dimethyltryptamine (DMT) flatten the brain’s functional hierarchy while the complexity of local activity rises (Vohryzek et al., 2025). That work frames the puzzle well but it defines hierarchy through proximity to thermodynamic equilibrium, without measuring the geometry of the dynamical state space directly. At any instant, activity across the whole cortex forms a single pattern, which can be treated as one point in an abstract space; as that pattern shifts from moment to moment, the point moves, tracing out a path. The geometry of that path, how much of the space it roams over, and how many independent directions it needs to do so, is what the two accounts disagree about: the entropic-brain hypothesis predicts that psychedelics enlarge and enrich this shape, whereas the integration account predicts they flatten it. Existing measures approach that shape only indirectly: functional connectivity quantifies coupling between regions, gradient embeddings describe a connectivity-similarity space, LEiDA (Cabral et al., 2017) captures recurrent phase-locking states, and predictive-coding accounts such as Relaxed Beliefs under Psychedelics (REBUS) (Carhart-Harris & Friston, 2019) describe a flattened free-energy landscape in conceptual terms. None quantifies the intrinsic dimensionality of the path that whole-brain activity traces through state space, or applies the same measure across spatial scales.

Answering this question depends on how precisely each individual’s brain dynamics can be resolved. We therefore adopted a precision-imaging approach, analyzing a densely-sampled dataset in which each participant was scanned across 11 to 19 sessions, including baseline, acute psilocybin, and three weeks of follow-up (Siegel et al., 2024), tracking the shape of this trajectory in a single brain across many hundreds of minutes of within-subject data. We examined that geometry at two spatial scales: a fine, meso-scale defined by the vertices of the reconstructed cortical surface (roughly 2 mm), and a coarse, macro-scale defined by cytoarchitectonically and functionally contiguous regions of a functional atlas (roughly 3 cm). Applying the same analysis at both is what makes the local-versus-global question tractable within one dataset.

We computed two complementary measures of complexity. Normalized global spatial complexity (NGSC) gives the moment-to-moment entropy of the BOLD signal at either scale, so a single index reports local and global disorder side by side. Complex Harmonics Decomposition (CHARM) is a manifold-learning technique that captures the shape traced by the combined regional time courses and returns its effective dimensionality: roughly, the number of independent activity patterns needed to trace the brain’s trajectory in state space (Deco et al., 2025). It has not previously been applied to psychedelics and is well suited to a state defined by distributed, long-range coordination. We then characterize how that geometry is arranged and how it moves: Procrustes analysis of the network-resolved manifolds gives an interpretable distance metric (Gower, 1975) indexing how far each network sits from the global state and from the others, and LEiDA identifies recurrent whole-brain states and their transitions (Cabral et al., 2017), a discrete-state account complementary to the continuous manifold measured by CHARM.

Two secondary questions follow. First, whether the manifold change persists once the acute state has passed, tested by comparing network geometry before and three weeks after dosing. Second, whether it generalizes, tested against independent DMT and LSD cohorts (Timmermann et al., 2023; Carhart-Harris et al., 2016) to ask whether a simple tryptamine and an ergoline move the manifold alike.

We hypothesised, following the entropic brain account, that psilocybin would expand the brain’s dynamical manifold, producing higher effective dimensionality, more frequent and variable transitions between states, and greater signal complexity across spatial scales. The competing possibility, from the integration and complexity-science literatures, is that simplification and complexification diverge across spatial scales rather than moving together. Distinguishing these accounts is the aim of the present study, and CHARM allows us to do so directly, in what is, to our knowledge, its first application to a psychedelic state.

## Results

### 2.1 Psilocybin simplifies the geometry of brain dynamics while spatial complexity diverges across scales

Psilocybin lowered the effective dimensionality of global brain dynamics. Using CHARM, manifold effective dimensionality (the participation ratio of the manifold eigenvalue spectrum) decreased from 15.10 ± 0.74 under placebo to 12.98 ± 1.83 (t(95) = -4.68, *p* = 9.4 × 10^-6^; Fig. 1a), indicating that the dynamic trajectory occupied fewer functional dimensions. In plain terms, fewer independent patterns of activity were needed to describe the brain’s moment-to-moment trajectory under psilocybin, with more of the variance carried by a few leading modes. This reduction was also significant at the participant level (paired t(6) = − 2.73, p = 0.034; Supplementary Note 3). The same reduction was present at the vertex scale, where dimensionality also decreased significantly (t(95) = -2.50, p = 0.014).

**Figure 1:**
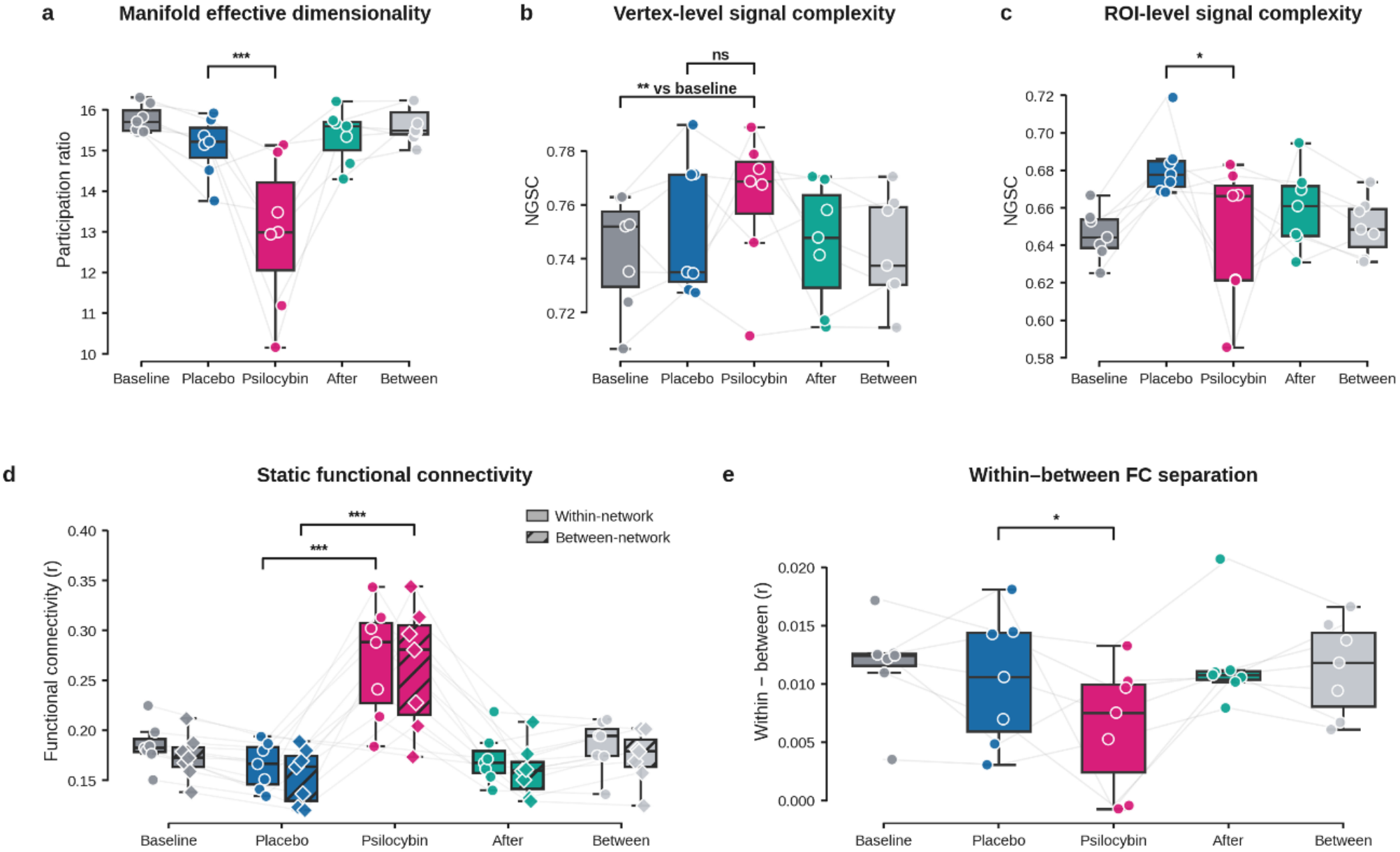
Psilocybin simplifies global brain dynamics while producing scale-dependent changes in spatial complexity and greater functional integration. (a) Manifold effective dimensionality decreased under psilocybin relative to placebo, indicating that whole-brain dynamics occupied fewer effective dimensions. (b,c) Psilocybin produced scale-dependent changes in normalized global spatial complexity (NGSC). (b) At the vertex level, NGSC was increased relative to drug-free baseline but did not differ significantly from placebo. (c) At the ROI level, NGSC was reduced relative to placebo. (d) Both within- and between-network functional connectivity increased under psilocybin; solid boxes and circles denote within-network connectivity, whereas hatched boxes and diamonds denote between-network connectivity. (e) The difference between within- and between-network connectivity was reduced under psilocybin, indicating diminished functional segregation between large-scale networks. Points represent individual participants (n = 7), with faint lines connecting repeated measurements from the same participant. Box plots show the median and interquartile range. Baseline, grey; placebo, blue; psilocybin, magenta; after, teal; between-session, light grey. Statistical significance using linear mixed effects models is indicated above the corresponding comparisons (*p < 0.05, **p < 0.01, ***p < 0.001; ns, not significant).

Spatial signal complexity, by contrast, depended on scale. A within-participant Scale × Condition test (difference-in-differences, psilocybin vs placebo) showed a significant interaction (t(6) = 3.38, p = 0.015; not significant against drug-free baseline, p = 0.24), in which normalized global spatial complexity (NGSC) moved in opposite directions at the two scales. At the coarse network (ROI) scale it decreased relative to placebo, from 0.683 ± 0.017 to 0.646 ± 0.037 (t(95) = -2.53, p = 0.013; participant-level paired p = 0.106, Supplementary Note 3; Fig. 1c), paralleling the decrease in manifold dimensionality. At the fine vertex scale it increased, reaching significance against drug-free baseline (β = 0.018, t(95) = 2.89, p = 0.0047; Fig. 1b) but not against placebo (t(95) = 1.05, p = 0.297). This vertex-scale increase was spatially widespread across the cortex (Fig. 2c): the psilocybin-minus-placebo effect was positive over roughly three-quarters of the cortical surface, with the largest increases in association cortex; a smaller set of regions decreased. Intriguingly, the global and local effects were coupled across participants: individuals whose manifold compressed most showed the most positive change in vertex-scale complexity (Pearson *r* = -0.79, p = 0.033; Fig. 2a), suggesting that the two scales are not independent measures but two faces of one reorganization. The compression itself reflects a redistribution of variance from the tail of the manifold spectrum into its leading modes (30.2% to 35.7% in modes 1-3, p = 0.047; Fig. 2b).

**Figure 2:**
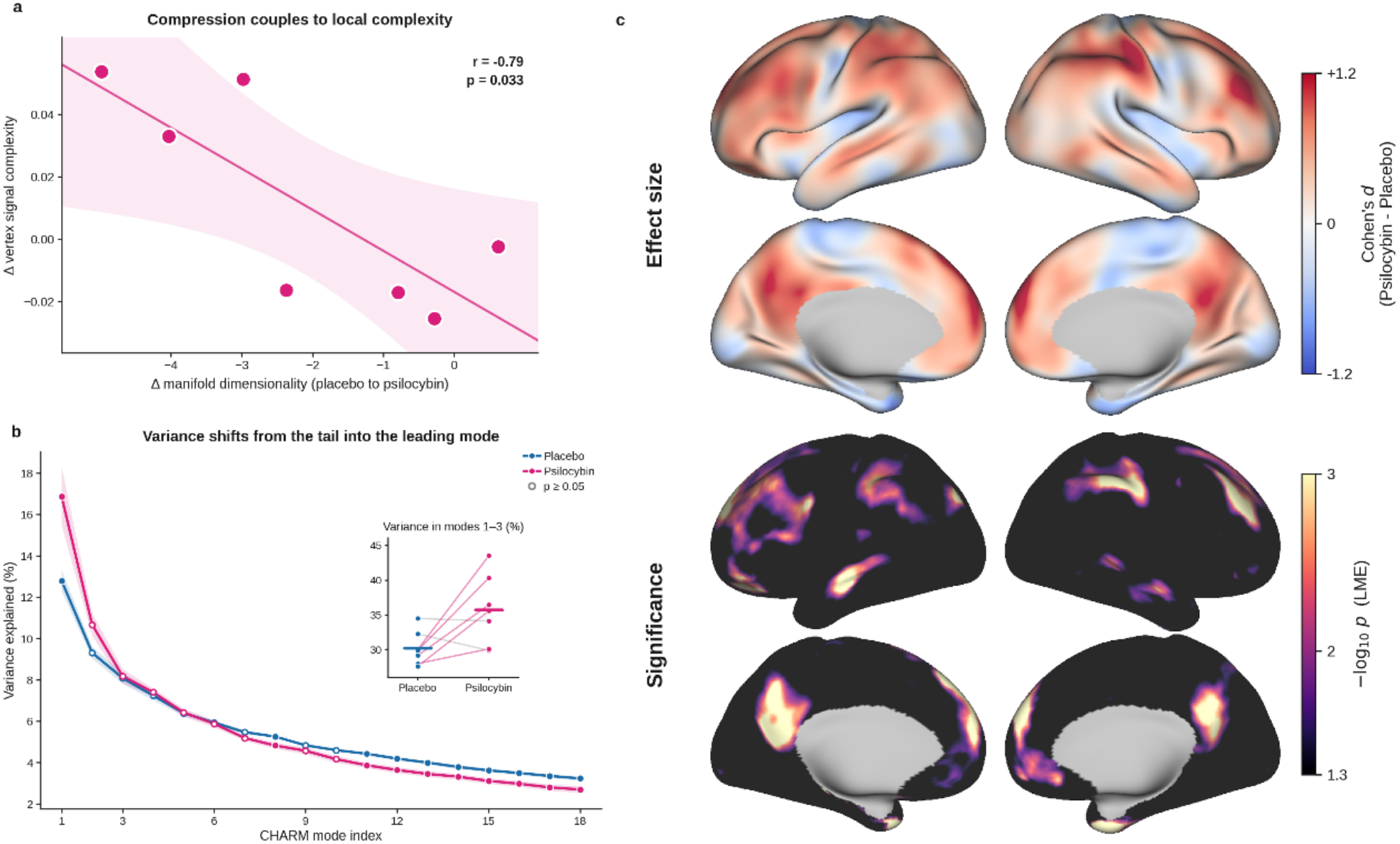
The paradox of scale: as global dynamics compress into fewer dimensions, vertex-level complexity rises across the cortex. (a) Within-participant coupling between the two scales. Each point is one participant (n = 7), plotting the placebo-to-psilocybin change in manifold effective dimensionality (leftward = greater compression) against the change in vertex-scale NGSC (upward = greater local complexity). Participants whose manifold compressed most were those whose vertex-scale complexity rose most (Pearson r = −0.79, p = 0.033); the line is the least-squares fit and the shaded band its 95% confidence interval. (b) CHARM eigenspectrum, each scan normalised so its modes sum to 100% of variance. Under psilocybin the leading modes absorb more variance, with the two spectra crossing near mode 6. Open markers denote modes at which the placebo-psilocybin difference does not reach p < 0.05. Inset, variance carried by the three leading modes increased from 30.2% to 35.7% under psilocybin (paired t(6) = 2.49, p = 0.047; 5/7 participants), the redistribution that underlies the drop in effective dimensionality. (c) Cortical topography of the psilocybin effect on vertex-level NGSC, on the inflated fs_LR 32k surface (lateral and medial views, both hemispheres). Top, effect size (Cohen’s d, psilocybin - placebo): warm denotes greater vertex-scale complexity under psilocybin, cool denotes lower; the effect is positive over most of the cortical surface, concentrated in association cortex. Bottom, vertices at which the linear mixed-effects contrast reaches p < 0.05 (uncorrected), coloured by -log_10_ p; non-significant cortex is shown in black and the medial wall in grey. Maps are surface-smoothed at 8 mm FWHM for display.

This reorganization occurred alongside increases in static functional connectivity. Both within-network (averaged across networks; t(95) = 6.66, *p = 1.8 × 10*^-9^) and between-network connectivity (t(95) = 6.62, *p* = 2.1 × 10^-9^; Fig. 1d) were elevated under psilocybin relative to placebo. The separation between them (within minus between) narrowed significantly (t(95) = -2.00, p = 0.049; Fig. 1e), so that within- and between-network connectivity converged. Modularity (Q) did not differ across conditions (p = 0.25). The participation coefficient, a graph-theoretic measure distinct from the CHARM participation ratio, showed a non-significant trend toward greater within-module specialization relative to baseline (p = 0.097).

Because several of these metrics concern whole-brain signal, we assessed sensitivity to global signal regression (GSR; Supplementary Note 1). The results separated by scale. The vertex-scale complexity increase was preserved and strengthened under GSR, reaching significance against placebo (t(95) = 3.91, p = 1.7 × 10^−4^), indicating that the local complexity rise is independent of the shared global signal. The global-scale effects were global-signal-dependent: the reduction in manifold dimensionality attenuated to non-significance (t(95) = -1.34, p = 0.18), the global-local coupling did not persist (r = -0.47, p = 0.29), the ROI-scale complexity decrease reversed to a significant increase (t(95) = 3.55, p = 5.9 × 10^−4^), and the connectivity increases reversed to significant decreases (within-network t(95) = -3.40; between-network t(95) = -3.42; Supplementary Table 1), as expected given that GSR removes shared variance by construction. Under GSR, complexity therefore increased at both scales, so the scale dissociation was evident only without GSR.

### 2.2 Geometric relationships between brain networks under psilocybin

Having shown that psilocybin contracts the global manifold (Section 2.1), we next asked how this contraction rearranges the geometric relationships between resting-state networks. We used two Procrustes-based metrics computed on the network-resolved manifolds: (i) network-to-global distance, the distance of each network’s manifold from the global geometric center of the state space (smaller values indicate closer alignment with the whole-brain state), and (ii) inter-network distance, the pairwise geometric distance between networks (larger values indicate greater differentiation).

Network geometry changed less consistently than global dimensionality. In linear mixed-effects models, network-to-global distance showed no significant effect of condition (F(4,767) = 1.81, p = 0.12) and no Condition × Network interaction (F(28,767) = 0.89, p = 0.63). Descriptively, most networks moved closer to the global geometric centre under psilocybin, with the largest acute shifts in the auditory, ventral attention, and somatomotor networks (Fig. 3b), but this shift was not statistically reliable. Inter-network distance, by contrast, varied with condition (F(4,767) = 7.34, p = 8.3 × 10^−6^), with a weaker Condition × Network interaction (F(28,767) = 1.55, p = 0.036).

**Figure 3:**
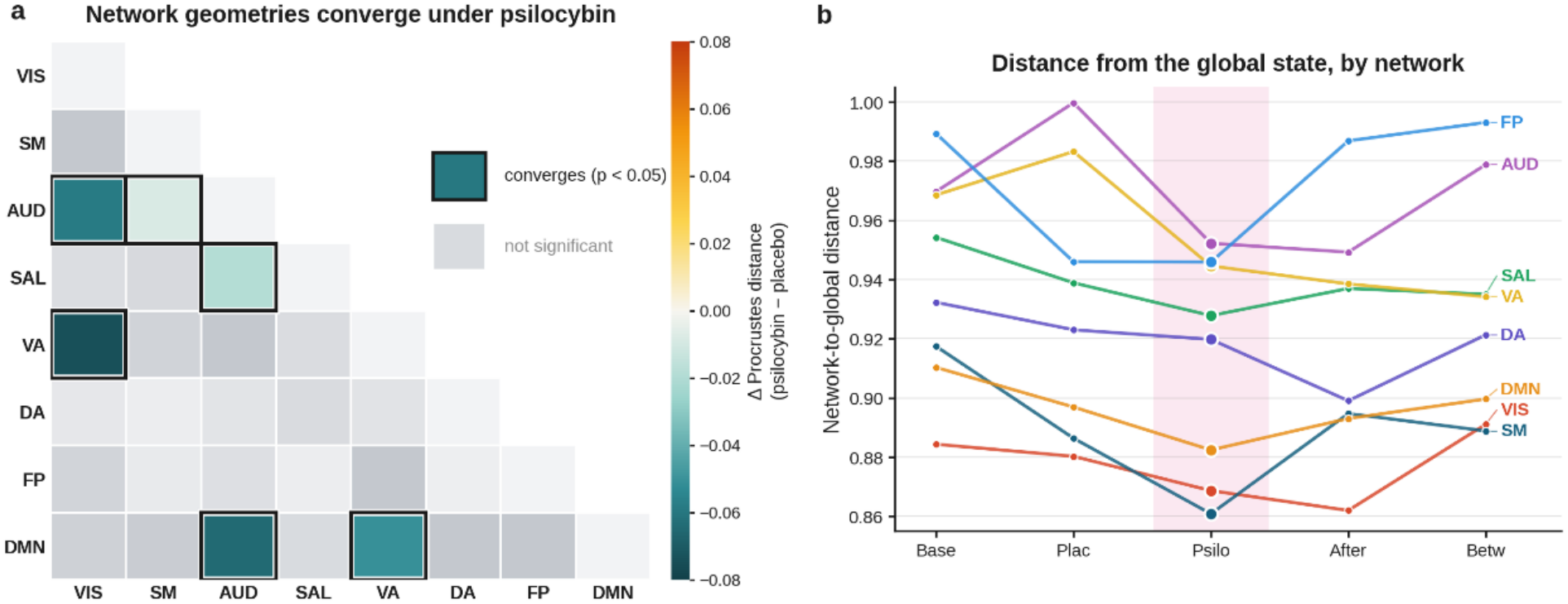
Geometry between resting-state networks under psilocybin. Network geometry was quantified from Procrustes distances on the network-resolved CHARM manifolds, across the eight Gordon networks (VIS, visual; SM, somatomotor; AUD, auditory; SAL, salience; VA, ventral attention; DA, dorsal attention; FP, frontoparietal; DMN, default mode). (a) Change in pairwise inter-network Procrustes distance under psilocybin relative to placebo, for all 28 network pairs (n = 7 participants). Cell colour encodes the signed difference (teal, networks converged; orange, diverged; scale capped at ±0.08). The six pairs outlined and shown at full colour are those with permutation p < 0.05 (key in panel a), and the remaining pairs are faded toward grey. All six were convergences (Δ = -0.008 to -0.074), four of them involving the auditory network, but none was significant at the participant level (paired p = 0.098–0.14), so these pairwise effects are exploratory. (b) Network-to-global distance (each network’s distance from the global geometric centre of the state space) across the five conditions (Base, baseline; Plac, placebo; Psilo, psilocybin; After, 3-week follow-up; Betw, between-session). The psilocybin column is shaded. Descriptively, most networks moved closer to the global centre under psilocybin, with the largest acute shifts in the auditory, ventral attention, and somatomotor networks; the condition effect on network-to-global distance was not significant (Section 2.2). Lines are group means across participants (n = 7); networks are labelled at right.

At the level of individual network pairs, six pairs showed a change in inter-network distance with permutation p < 0.05, all of them convergences and four of them involving the auditory network (auditory-somatomotor, default mode-auditory, salience-auditory, visual-auditory, default mode-ventral attention, and visual-ventral attention; Δ = -0.008 to -0.074, d_z = -0.64 to -0.74; Fig. 3a), but none was significant at the participant level (paired t(6), p = 0.098–0.14). In the placebo condition, the auditory network was more peripheral than the default mode (F(1,767) = 12.24, p = 4.9 × 10^−4^), visual (F(1,767) = 16.53, p = 5.3 × 10^−5^) and somatomotor networks (F(1,767) = 14.88, p = 1.2 × 10^−4^), but not the ventral attention network (F(1,767) = 0.31, p = 0.58), and auditory distances lay close to the ceiling of the measure (0.9995–0.9998); its acute shift toward the centre did not reach significance against placebo (network-to-global t(6) = -1.25, p = 0.258; mean inter-network distance t(6) = -0.80, p = 0.452). We therefore treat the auditory reorganization as a convergent but exploratory motif.

### 2.3 Psilocybin slows the kinetics of recurrent brain states

To characterize the discrete dynamics underlying the manifold contraction, we applied a leading-eigenvector state analysis adapted from LEiDA, which identifies recurrent whole-brain connectivity states and the kinetics of switching between them. Whereas CHARM describes the continuous geometry of the state-space trajectory, LEiDA resolves that trajectory into a finite set of recurrent states and the transitions among them, providing a complementary, discrete-state view of the same dynamics. Leading eigenvectors were clustered into six recurrent states (K = 6, fixed a priori from previous methodological work; Methods 4.10). State kinetics slowed under psilocybin. The rate of transitions between states decreased relative to placebo (p = 5.6 × 10^−4^; Fig. 4a), as did the occupancy entropy of the state distribution (p = 5.3 × 10^−4^; Fig. 4b). The trajectory therefore moved between recurrent states more slowly and with occupancy concentrated in fewer states, the discrete-state counterpart of the reduced manifold dimensionality reported in Section 2.1.

**Figure 4:**
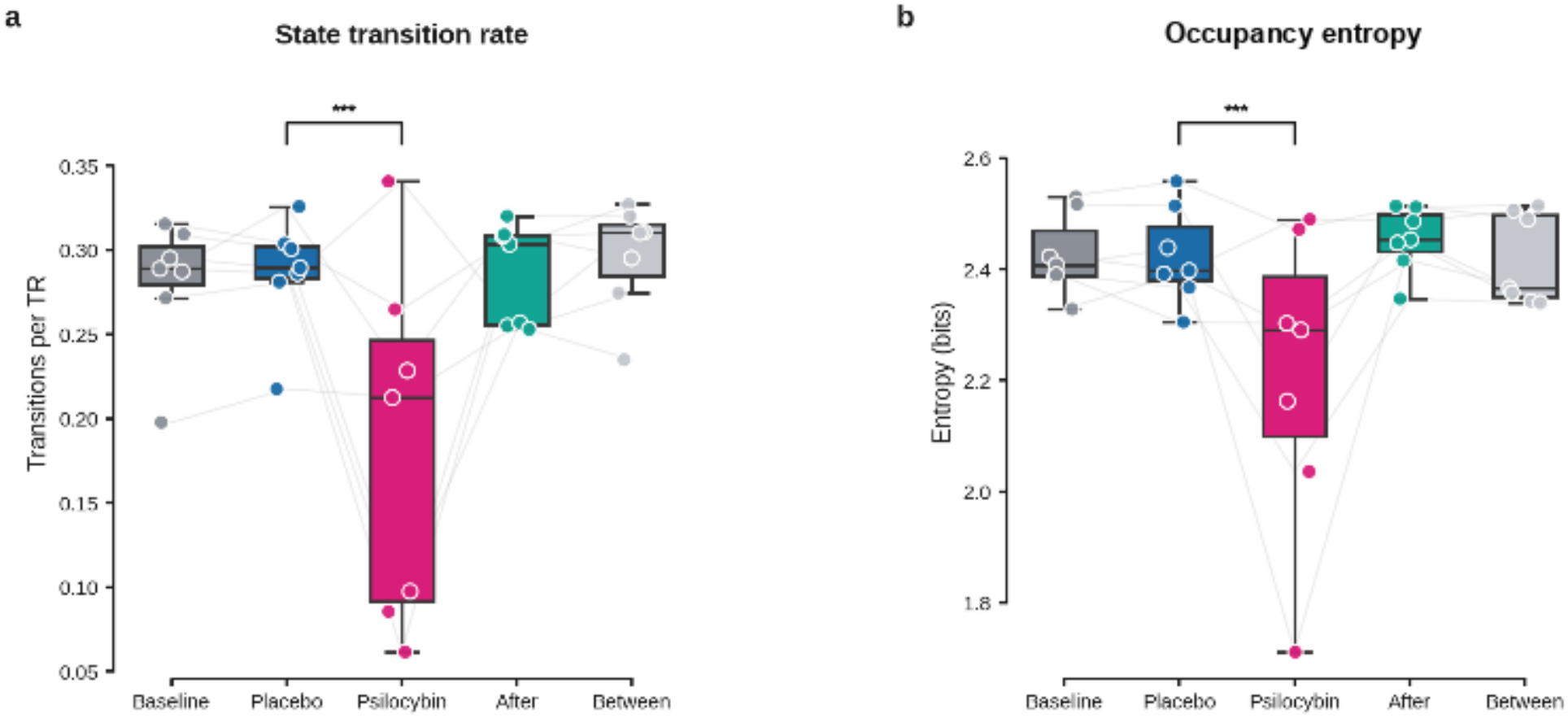
Under psilocybin the discrete state dynamics slow. Six recurrent whole-brain states were identified by k-means clustering (K = 6) of the leading eigenvectors of sliding-window correlation matrices. Panels compare psilocybin with placebo unless otherwise noted; n = 7 participants. (a) The rate of transitions between states and (b) the occupancy entropy of the state distribution both decreased under psilocybin and returned toward baseline afterward. Box plots show median and interquartile range; points are individual participants with faint lines connecting repeated sessions; significance is from the all-scan linear mixed-effects model (psilocybin vs placebo; ***p < 0.001), whereas at the participant level the decreases were not significant (paired p = 0.053 and 0.087; Supplementary Note 3). Baseline, grey; placebo, blue; psilocybin, magenta; after, teal; between-session, light grey.

Under global signal regression, the occupancy-entropy reduction was abolished (t(95) = *−* 0.37, p = 0.71; Supplementary Note 1), indicating that this effect depends on the global signal; the transition-rate effect could not be assessed under GSR (Supplementary Note 1).

### 2.4 Global effects largely resolve while networks remain closer to the global state three weeks after dosing

To test which effects persisted, we compared the post-acute (“After”) condition, scanned three weeks after dosing, against the baseline and placebo conditions.

The acute global simplification largely resolved, but not uniformly. LEiDA kinetics returned to baseline (transition rate p = 0.60; occupancy entropy p = 0.24; Fig. 4a, b), as did vertex-scale spatial complexity (0.745 → 0.747; t(95) = 1.43, p = 0.16; Fig. 1b) and vertex-scale manifold dimensionality (t(95) = 1.53, p = 0.13). Manifold dimensionality at the ROI level was not significantly different from baseline, with only a residual reduction at trend level (15.73 → 15.46; t(95) = -1.76, p = 0.082; Fig. 1a). At the network scale, however, spatial complexity did not merely recover but rebounded above baseline (ROI NGSC 0.647 → 0.659; t(95) = 2.73, p = 0.008, uncorrected, attenuating to trend level under GSR, Supplementary Note 1; Fig. 1c), reversing the direction of its acute decrease. Functional connectivity showed a non-significant trend toward reduction relative to baseline, both within-network (p = 0.052) and between-network (p = 0.055; Fig. 1d).

Network-level geometry, by contrast, did not fully return to baseline. Averaged across networks, network-to-global distance was lower in the After condition than at baseline (F(1,767) = 17.9, p = 2.6 × 10^−5^; participant-level paired t(6) = −3.22, p = 0.018), indicating that networks remained closer to the global brain state three weeks after dosing. The model showed no Condition × Network interaction overall (F(28,767) = 0.89, p = 0.63), and mean inter-network distance did not differ from baseline (F(1,767) = 2.18, p = 0.14; participant-level p = 0.34) (Fig. 5).

**Figure 5:**
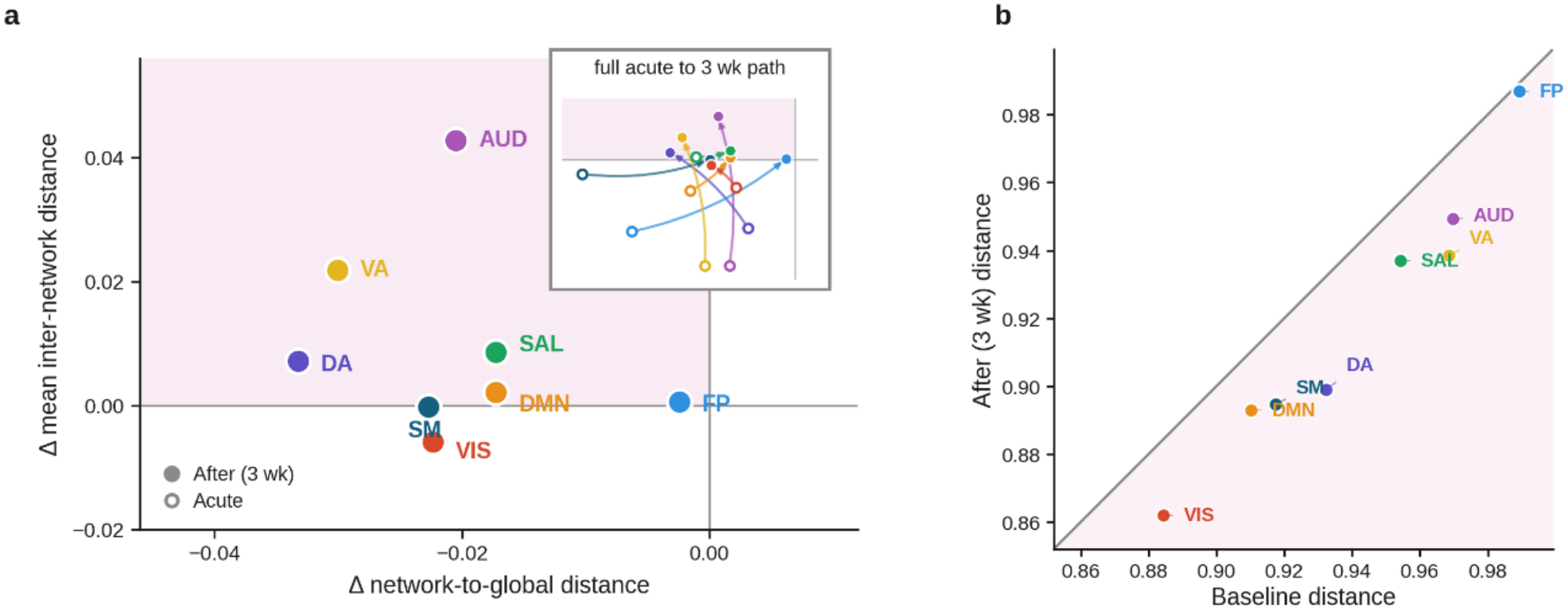
Three weeks after dosing, networks are drawn toward the global brain state. Network geometry three weeks after psilocybin, comparing the post-acute “After” session (3 weeks after psilocybin) with baseline (n = 7 participants), across the eight Gordon networks. (a) Integration-differentiation plane. Each point is one network, positioned by its change from baseline in two geometric coordinates: the horizontal axis is the change in network-to-global distance (leftward = moved closer to the global geometric centre, i.e. more integrated) and the vertical axis is the change in mean inter-network distance (upward = more distinct from other networks, i.e. more differentiated). Filled points show the After (3-week) state; the shaded region marks the upper-left quadrant (closer to the global centre and more distinct from other networks). At three weeks seven of eight networks lay closer to the global centre than at baseline (the frontoparietal network was essentially unchanged); changes in inter-network distance were mixed and not significant on average (Section 2.4). Inset, the acute → 3-week trajectory of each network (open marker, acute; filled marker, After). (b) Network-to-global distance at baseline versus at three weeks. Seven of eight networks lie below the identity line (the frontoparietal network lies essentially on it), indicating that most networks sat closer to the global brain state three weeks after dosing than at baseline. The rank order of networks was largely preserved, so the system contracted toward the global state without losing its relative geometric organization.

### 2.5 The dimensional collapse is observed under DMT but not LSD

To ask whether the psilocybin phenotype generalizes across the psychedelic class, we applied the same manifold and state-dynamic analyses to independent cohorts given N,N-dimethyltryptamine (DMT, n = 20) and lysergic acid diethylamide (LSD, n = 15). The DMT dataset was available only as ROI-level time series, so the cross-drug comparison is restricted to the macro (ROI) scale and is assessed within each cohort against its own placebo (Fig. 6).

**Figure 6:**
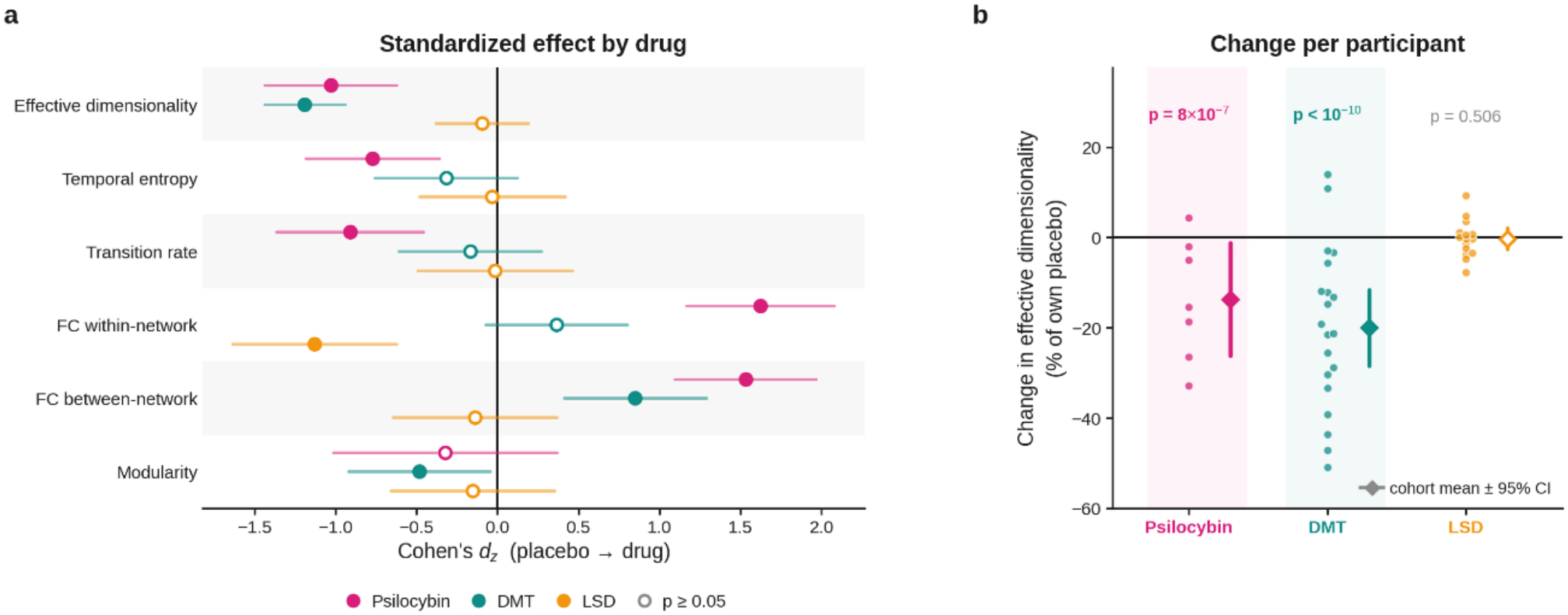
The manifold contraction generalizes to a second tryptamine (DMT) but not to LSD, while kinetic and complexity effects differ across drugs. The psilocybin analyses were repeated in independent cohorts given DMT (n = 20) and LSD (n = 15), each compared with its own control condition at the ROI scale. (a) Standardized effect of each drug (Cohen’s d_z, control → drug) across six global measures; points are effect sizes and horizontal lines 95% confidence intervals, with filled markers denoting p < 0.05. Effective dimensionality decreased under both tryptamines (psilocybin d_z = − 1.03, paired p = 0.034; DMT d_z = −1.19, p = 3.9 × 10^− 5^) but not under LSD (d_z = −0.10, p = 0.71). Psilocybin transition rate and occupancy entropy decreased in the all-scan mixed-effects model but not at the participant level (paired p = 0.053 and 0.087), and neither changed significantly under DMT or LSD. Functional-connectivity and modularity changes differed across drugs. (b) Change in manifold effective dimensionality per participant, expressed as a percentage of that participant’s own control value; small points are individual participants, and the diamond and bar show the cohort mean ± 95% CI. Both tryptamines show a within-participant reduction in dimensionality (psilocybin paired p = 0.034; DMT p = 3.9 × 10^−5^), whereas LSD does not (p = 0.71).

The manifold contraction replicated under DMT. Effective dimensionality decreased from 8.76 to 7.07 (t(19) = -5.32, p = 3.9 × 10^−5^), a proportional reduction (≈ 19%) comparable to psilocybin (≈ 14%; Fig. 6b). The kinetic slowing, however, did not reproduce: both the transition rate (Cohen’s d = -0.21) and occupancy entropy (2.32 → 2.27, d = -0.27) shifted in the same direction as psilocybin but were small and non-significant (transition rate p = 0.46; entropy p = 0.17), and ROI-level spatial complexity likewise shifted non-significantly (0.646 → 0.632; p = 0.11). Thus the dimensional collapse replicated in a second tryptamine and an independent dataset, whereas the discrete-state slowing seen under psilocybin was not statistically reproduced here.

LSD showed a different profile. Manifold dimensionality was essentially unchanged (16.14 → 16.08; t(14) = -0.38, p = 0.71; Fig. 6b), in contrast to the ≈ 14-19% reductions under the tryptamines, and state kinetics did not slow (transition rate and occupancy entropy both non-significant). ROI-level spatial complexity, however, increased robustly (0.600 → 0.618; t(14) = 2.84, p = 0.013). Within these data, the dimensional collapse was therefore observed only under the tryptamines, while the ergoline increased spatial complexity without a measurable change in effective dimensionality or state kinetics; direct cross-cohort contrasts, however, were not significant (all |z| < 1.96).

This pattern must be read against prior work, which has generally grouped LSD with the tryptamines. Both LSD and psilocybin contract the principal cortical gradient (Girn et al., 2022), and LSD, psilocybin, and DMT have been reported to flatten the functional hierarchy while increasing local complexity (Vohryzek et al., 2025). Our LSD findings agree on the complexity increase but not on dimensionality, which LSD did not reduce here. This need not be a contradiction: gradient and hierarchy indices describe the differentiation of cortical zones, whereas the manifold participation ratio describes the dimensionality of the dynamical trajectory, and LSD may flatten the former while leaving the latter intact.

Under global signal regression, these cross-drug effects diverged. The DMT dimensional collapse did not persist (*t*(19) = −0.58, *p* = 0.57; Supplementary Note 2), indicating that the shared tryptamine contraction is global-signal-dependent, whereas the LSD ROI-complexity increase strengthened under GSR (t(14) = 3.47, p = 0.0038). Under GSR, ROI-scale complexity increased under all three drugs (psilocybin, Supplementary Note 1; DMT, t(19) = 3.37, p = 0.003, Supplementary Note 2).

## Discussion

This work provides a multiscale, geometric account for understanding how psilocybin reorganizes brain dynamics. Rather than a uniform increase in entropy, we find that the brain under psilocybin is *globally simpler yet locally richer*: the dynamical trajectory contracts into a lower-dimensional, more slowly explored manifold, while at the finest (vertex) scale spatial signal complexity increases relative to baseline, and relative to methylphenidate after global signal regression. This scale-dependent dissociation helps reconcile two apparently opposed descriptions of the psychedelic state, one emphasising increased signal complexity and the other reduced dimensionality, by showing that they hold at different spatial scales rather than contradicting one another: local complexity rises even as the global trajectory occupies fewer dimensions. This runs against the entropic-brain prediction that the manifold would expand, and the dimensional contraction was replicated under DMT but not LSD, which increased spatial complexity without reducing dimensionality, although the cross-cohort contrasts were not significant. These changes were accompanied by greater functional integration between large-scale networks. The reorganisation also outlasts the acute state. Three weeks after dosing, global dynamics had largely returned to baseline while networks remained closer to the global brain state than at baseline. The functional significance of this residual reorganisation, and whether it relates to the longer-term effects of psilocybin reported elsewhere, remains to be established.

## Methods

### 4.1 Dataset

We conducted a secondary analysis of a publicly available neuroimaging dataset hosted on OpenNeuro (dataset ds006072, version 1.0.5) derived from the randomized cross-over clinical trial originally reported by Siegel et al. (2024). The study investigated the acute and post-acute effects of 25 mg psilocybin and 40 mg methylphenidate (MPH) as an active control in healthy adults using longitudinal MRI. Participants underwent neuroimaging during five key periods: baseline, acute drug 1 or 2 (60 to 180 minutes postdose), between-session washout, and post-drug follow-up. Acute drug 1 and acute drug 2 corresponded to psilocybin or MPH in a randomized cross-over design. Because methylphenidate served as the active control condition, it is labelled “placebo” in most of the Results, figures and tables for consistency with the DMT and LSD cohorts (and MPH or methylphenidate where named explicitly); for the psilocybin cohort, contrasts against “placebo” therefore refer to the methylphenidate condition. The dataset includes structural and resting-state fMRI data acquired across 11 to 19 sessions per participant (105 sessions in total), enabling precision functional mapping at the individual level. In the original design each drug-free window (baseline, between the two drug sessions, and after them) included at least three imaging sessions (Siegel et al., 2024). Four sessions from one participant had no framewise displacement estimates and could not be motion-scrubbed, so they were excluded. The analysis therefore used 101 sessions: 34 baseline (3 to 7 per participant), 7 psilocybin, 7 methylphenidate, 23 between-session (3 to 4 per participant) and 30 follow-up (3 to 8 per participant), a mean of 14.4 sessions per participant (range 11 to 19).

The dataset is freely available on OpenNeuro under the Creative Commons CC0 license and contains no personally identifiable information. No new data were collected and no additional ethical approval was required for this reanalysis. The original psilocybin trial was approved by the Washington University School of Medicine Institutional Review Board and the Washington University Human Research Protection Office (study 202002165) and registered at ClinicalTrials.gov (NCT04501653); all participants gave written informed consent in accordance with the Declaration of Helsinki (Siegel et al., 2024). The LSD study was approved by the National Research Ethics Service committee London-West London, all participants gave written informed consent, and it followed the revised Declaration of Helsinki (Carhart-Harris et al., 2016). The DMT study was approved by the National Research Ethics Committee London-Brent and the Health Research Authority, all participants gave written informed consent, and it followed the revised Declaration of Helsinki (Timmermann et al., 2023).

### 4.2 Participants

Seven healthy adult participants (aged 18 to 45 years) were enrolled in the original trial. Inclusion criteria included prior psychedelic exposure (none within six months), while psychiatric illness (e.g. depression, psychosis, or substance use disorder) based on the DSM-5 was an exclusion criterion. Siegel et al. (2024) excluded one participant from their analyses because the participant could not tolerate fMRI on psilocybin and had trouble staying awake at later visits; this reanalysis retains all seven participants.

### 4.3 MRI acquisition

MRI acquisition parameters are as reported in Siegel et al. (2024). Neuroimaging was performed on a Siemens Prisma scanner at Washington University in Saint Louis. Each session included structural and resting-state acquisitions. T1- and T2-weighted structural images were collected at 0.9 mm isotropic resolution with real-time motion correction; structural scans from different sessions were averaged to improve segmentation and non-linear registration. Resting-state fMRI used a multi-echo, multiband gradient-echo EPI sequence (2 mm isotropic voxels; TR = 1,761 ms; five echoes at TE = 14.20, 38.93, 63.66, 88.39, and 113.12 ms; flip angle = 68°; multiband factor = 6; in-plane GRAPPA = 2; 72 axial slices). Each resting-state fMRI run comprised 510 volumes (∼15 min) plus three electronic-noise frames, and two runs were acquired per session. During resting-state fMRI, participants were instructed to remain still and maintain visual fixation on a centrally presented crosshair on a black background; head motion was monitored in real time with FIRMM, and drowsiness was tracked with EyeLink eye-tracking.

### 4.4 Resting-state fMRI preprocessing

We used preprocessed derivatives from the publicly available OpenNeuro dataset ds006072 (version 1.0.5) rather than performing raw preprocessing ourselves. These derivatives were generated using the original investigators’ in-house multi-echo fMRI pipeline as described in Siegel et al. (2024). Preprocessing steps included NORDIC denoising, slice-timing correction, susceptibility distortion correction, motion realignment, and optimal multi-echo combination via weighted summation. Structural images were used for normalisation and nonlinear registration to standard space. After projection to surface/grayordinates space (CIFTI, fs_LR 32k), band-pass filtering and nuisance regression were applied, using tissue signals from white matter, ventricles, and extra-axial CSF. Volumes exceeding a framewise displacement (FD) threshold of 0.3 mm were flagged and scrubbed by the original pipeline.

For our analyses, we used the minimally denoised, surface-based timeseries provided by the dataset, in which high-motion frames had already been scrubbed (censored by the original pipeline). Since the data had already undergone bandpass filtering (0.009-0.08 Hz) during the original preprocessing, we applied only scan-specific standardisation: z-scoring each parcel’s time series within each scan to ensure comparable amplitudes for geometric analyses. No additional filtering or regression was performed; frames flagged by the original pipeline (FD > 0.3 mm) were excluded (Methods 4.5). All subsequent functional connectivity, manifold embedding, and geometric analyses were based on these curated timeseries.

### 4.5 Time Series Extraction

Regional timeseries were extracted from the preprocessed CIFTI grayordinates data available on OpenNeuro using the Gordon 333 cortical parcellation (Gordon et al., 2016). For each parcel, BOLD signals were averaged across constituent vertices at each timepoint. Each parcel’s timeseries was z-scored. Frames flagged by the original pipeline (FD > 0.3 mm) were excluded from all analyses; no additional confound regression or filtering was performed.

### 4.6 Validation Datasets (DMT and LSD)

To determine the pharmacological specificity of the observed manifold reorganization, we analyzed two independent, publicly available fMRI datasets involving N,N-dimethyltryptamine (DMT) and lysergic acid diethylamide (LSD). The LSD cohort data were obtained from the OpenNeuro repository (accession number ds003059), derived from a within-subject, placebo-controlled study originally reported by Carhart-Harris et al. (2016). Fifteen healthy volunteers with usable BOLD data (of 20 enrolled; mean age = 30.5 ± 8.0 years) underwent resting-state scanning during two separate sessions: following intravenous infusion of 75 µg LSD and following placebo saline. Participants were aged 21 years or older, had previous experience with a classic psychedelic and no psychedelic use within 6 weeks of the first scanning day, and were excluded for a personal history of diagnosed psychiatric illness, a family history of psychotic disorder, pregnancy, problematic alcohol use (more than 40 units per week) or a medically significant condition (Carhart-Harris et al., 2016). Images were acquired on a 3T GE HDx scanner (TR = 2000 ms, TE = 35 ms, 3.4 mm isotropic voxels). Analyses used the third resting-state run of each session.

The DMT cohort data were derived from the study reported by Timmermann et al. (2023). Twenty healthy volunteers (mean age = 33.5 ± 7.9 years; 7 female) participated in a within-subject, placebo-controlled, counterbalanced design involving intravenous injection of 20 mg DMT fumarate and placebo saline. fMRI data were acquired on a 3T Siemens Magnetom Verio scanner (TR = 2000 ms, TE = 30 ms, 3 mm isotropic voxels). DMT and placebo-saline sessions were compared within subject using the full resting-state acquisition (840 volumes, approximately 28 minutes). Volunteers were excluded for MR contraindications, no previous psychedelic experience, a previous adverse reaction to a psychedelic, physical or psychiatric illness making them unsuitable (for example diabetes, epilepsy or heart disease), a family history of psychotic disorder, or excessive use of alcohol or drugs of abuse (Timmermann et al., 2023). Timmermann et al. (2023) excluded four participants from their group fMRI analyses for head motion in the 8 min after injection; this reanalysis uses all 20. The designs of the three cohorts are compared in Supplementary Table 5.

To facilitate direct geometric comparison across datasets with varying acquisition protocols, validation analyses were harmonized at the macro-scale (region of interest) level. For the LSD dataset, regional time series were extracted using the Gordon 333 cortical parcellation, matching the primary psilocybin analysis. For the DMT dataset, regional time series were taken from the 112-region AAL parcellation (Tzourio-Mazoyer et al., 2002) provided in the source release. All regional time series were demeaned, detrended, and z-scored prior to manifold learning to ensure that differences in effective dimensionality and spatial complexity reflected topological changes rather than signal amplitude variances. Despite differences in parcellation resolution (333 vs. 112 regions), both atlases capture the requisite macro-scale network topology needed to assess global geometric stability.

### 4.7 Manifold embedding of resting-state fMRI (CHARM)

To characterize the latent geometry of brain activity, we embedded scan-level parcel time series into a low-dimensional manifold using Complex Harmonics Decomposition (CHARM), which models nonlocal interactions via a complex Schrödinger-kernel diffusion on timepoints (Deco et al., 2025). For each scan, parcel-wise BOLD signals were assembled as *X* ∈ ℝ^*M×N*^(*M* regions, *N* timepoints), and z-scored per parcel. A complex affinity matrix was constructed as

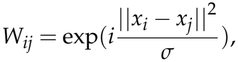

where 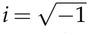, σ is the kernel bandwidth, *x*_*i*_∈ ℝ^*M*^ denotes the vector of parcel-wise BOLD signals across all regions at timepoint *i* (i.e., the *i*-th column of *X*). Thus, ‖*x*_*i*_ − *x*_*j*_ ‖^2^ denotes squared Euclidean distance between whole-brain activity patterns at timepoints *i* and *j*.

We set the kernel bandwidth *σ* = 70 and diffusion horizon *t* = 2. These parameters were determined empirically by analysing the eigenvalue spectrum of representative scans to ensure stable eigenspectrum structure and separation of non-trivial diffusion modes.

To model multi-step diffusion and nonlocal interference patterns, we computed the modulus-squared of the diffusion operator, yielding

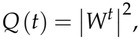

where t denotes the diffusion horizon (number of diffusion steps), and row-normalized it to yield a Markov transition matrix,

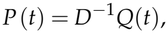

where *D*_*ii*_= ∑_*j*_ *Q*_*ij*_.

The CHARM embedding was obtained from the eigendecomposition of *P*(*t*), excluding the trivial first eigenvector. Embedding dimensionality was determined by identifying the first non-trivial eigenvalue satisfying *λ*_*idx*_ < 0.001, and setting *k* = min(18, *idx* − 2), with bounds checks to ensure valid dimensionality. An upper bound of 18 dimensions was imposed to ensure numerical stability and to exclude noise-dominated modes. In practice the eigenvalue threshold never fell below this bound, so the embedding dimensionality was 18 for every scan in all three cohorts; effective dimensionality (Section 4.8.1) is therefore the participation ratio of an 18-dimensional embedding and is bounded by 18.

Embedding coordinates are given by:

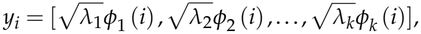

where *λ*_*j*_are eigenvalues and *ϕ*_*j*_(*i*) denotes the value of the *j*^*th*^eigenvector at timepoint *i*, defining the coordinate of brain state *i* along eigenmode *j*. Scaling eigenvectors by 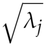 ensures that Euclidean distance in embedding space approximates diffusion distance between brain states.

Embeddings were computed independently for each fMRI scan, yielding scan-specific manifold representations of whole-brain activity trajectories. These scan-level manifolds were used to compute downstream geometric metrics, including manifold effective dimensionality (participation ratio) and RSN separation (Procrustes distance).

The same embedding was also computed at the vertex scale, with an upper bound of 1,000 dimensions.

### 4.8 Geometry-based metrics

#### 4.8.1 Manifold effective dimensionality (Participation ratio)

To quantify the complexity of latent brain trajectories, we computed the effective dimensionality for each scan as the participation ratio (PR) of the covariance eigenvalue spectrum derived from the CHARM embedding. Specifically, after projecting each scan’s parcellated timeseries onto the low-dimensional CHARM manifold (z-scored per dimension), we computed the covariance matrix across timepoints and extracted its eigenvalues {*λ*_*i*_}. The participation ratio was calculated as:

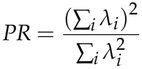

This metric reflects the effective number of embedding dimensions that contribute substantial variance to the latent trajectory. Higher PR values indicate greater dispersion of variance across dimensions, corresponding to more functionally “active” dimensions within the scan. Lower PR values indicate concentration of variance into fewer modes.

#### 4.8.2 Resting-state network separation (Procrustes distance)

We assessed the geometric distinctiveness of each resting-state network (RSN) by computing the Procrustes distance between its CHARM embedding and the global cortical embedding. Both embeddings were derived by projecting parcel-wise BOLD timeseries onto the CHARM manifold: the global embedding used all cortical parcels, while RSN embeddings were restricted to parcels belonging to each network. For each comparison, both sets of timepoint trajectories were z-scored per dimension and linearly interpolated to match the length of the shorter scan in each pair. Embeddings (the first *k*^′^= min(5, *k*) CHARM dimensions) were then aligned via orthogonal Procrustes analysis (allowing translation, scaling, and rotation, but not reflection), and the Procrustes distance was calculated as the normalized residual sum of squares between the aligned configurations. We derived two specific metrics from this procedure: (i) Network-to-Global Distance (Integration): The Procrustes distance between a specific RSN’s embedding and the global cortical embedding (all parcels). This serves as a measure of “Network Peripherality”; networks with high distances are geometrically segregated from the global core, while low values indicate integration into the global dynamic hub. (ii) Inter-Network Distance (Differentiation): The pairwise Procrustes distance between the embeddings of two distinct RSNs (e.g., DMN vs. Somatomotor). This quantifies the geometric distinctiveness of functional modules relative to one another.

Formally, given aligned embeddings *X* and *Y* (each *T* × *k*), the Procrustes distance was defined as:

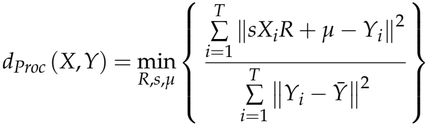

where *R* is an orthogonal rotation matrix, *s* is a scaling factor, and *µ* is a translation vector. This metric ranges from 0 (identical geometries after alignment) to 1 (maximal dissimilarity), and quantifies the geometric separation between network-specific and global brain dynamics in latent space.

For inter-network analyses, we applied the same procedure to compute pairwise Procrustes distance between RSN embeddings (e.g., DMN vs. SM), enabling quantification of condition-wise changes in RSN shape geometry across psychedelic and placebo states. All RSN analyses used a fixed set of eight networks from the Gordon 333 parcellation: default mode (DMN), visual (VIS), frontoparietal (FP), salience (SAL), dorsal attention (DA), ventral attention (VA), auditory (AUD), and somatomotor (SM).

The Procrustes distance metric demonstrated excellent split-half reliability (r = 0.997), and was not significantly influenced by temporal autocorrelation structure (mean phase-randomization z = 0.092), confirming the stability and specificity of our geometric measures.

### 4.9 Functional connectivity and network topology metrics

To compare manifold-based metrics with conventional network measures, we computed static FC and graph-theoretic topology metrics. Static FC matrices were constructed as pairwise Pearson correlations between parcel mean time-series using MATLAB’s corr function applied to parcel-by-time matrices. The resulting FC matrix was symmetric, with diagonal entries set to zero. Negative edge weights were set to zero prior to graph topology analyses, yielding a non-negative adjacency matrix *A*_*p*_= max(*A*,0).

Mean within-network FC was computed by averaging edge weights within each RSN block, excluding the diagonal, and then averaging across networks. Mean between-network FC was computed by first computing, for each RSN, the mean connectivity between parcels in that network and all parcels outside the network, and then averaging these RSN-level values across networks. Negative weights were excluded from these summaries.

#### 4.9.1 Modularity

Graph modularity *Q* was computed for each scan using the non-negative FC matrix *A*_*p*_. Modularity quantifies the degree to which the network decomposes into discrete modules with dense intra-module and sparse inter-module connectivity. Community structure was estimated using the Brain Connectivity Toolbox modularity optimization functions. Higher modularity values indicate stronger segregation of the network into modular structures.

### 4.9.2 Participation coefficient

The participation coefficient (PC) was calculated for each brain region to capture its diversity of intermodular connectivity. For node *i*, the PC is defined as:

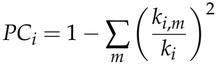

where *k*_*i,m*_ is the strength of connections from node *i* to module *m*, and *k*_*i*_ is the total strength of node *i*. High PC values indicate hub-like regions with widespread connectivity across modules, while low values indicate within-module specialization.

#### 4.9.3 Normalized Global Spatial Complexity (NGSC)

We quantified the entropy of spatial BOLD activity using Normalized Global Spatial Complexity (NGSC), following Siegel et al. (2024). NGSC treats the variance explained by spatial principal components as a probability distribution and computes its (log-normalized) Shannon entropy.

Let *X* ∈ ℝ^*M×N*^ be the preprocessed regional (or vertex-wise) BOLD matrix (M signals, N timepoints). PCA was performed in signal space *X*^*T*^∈ ℝ^*N*×*M*^, yielding eigenvalues of the spatial covariance matrix {*λ*_*i*_} corresponding to spatial principal components. Only strictly positive eigenvalues (*λ*_*i*_ > 10^−9^) were retained, yielding *K* components. These eigenvalues were normalized to form a probability distribution,

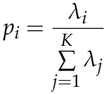

NGSC was then computed as the normalized Shannon entropy,

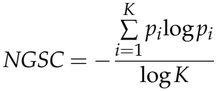

which constrains NGSC to the interval [0,1], irrespective of the number of signals. By construction, NGSC = 0 when variance is concentrated in a single spatial mode, and approaches 1 when variance is evenly distributed across spatial modes (maximal spatial complexity).

### 4.10 Brain state dynamics (LEiDA)

To characterize brain-state kinetics, we applied a sliding window of 30 TRs (step size = 1 TR) to each scan’s region-by-time matrix. Within each window, we computed a windowed FC matrix and extracted its leading eigenvector, forming a time-ordered sequence of leading eigenvectors for that scan. For each scan, these leading eigenvectors were clustered into *K* = 6 discrete states using k-means clustering (10 replicates, random initialization), producing a scan-specific sequence of LEiDA state labels.

We selected K = 6 based on previous methodological work demonstrating that this granularity optimizes the trade-off between cluster validity (e.g., Dunn score, Silhouette value) and test-retest reliability in resting-state fMRI (Vohryzek et al., 2020) while falling within the standard range (K = 5-10) previously used to characterize psilocybin-induced dynamics (Lord et al., 2019). From each scan’s state sequence, we computed switch rates and state occupancy entropy.

#### 4.10.1 LEiDA switch (transition) rate

Switch rate was defined as the proportion of state transitions between distinct LEiDA states per time window, i.e., the fraction of timepoints where the state assignment differed from the previous window:

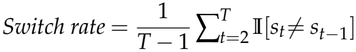

where *s*_*t*_ is the assigned LEiDA state at time *t, T* is the total number of windows, and I[*·*] is the indicator function.

#### 4.10.2 LEiDA occupancy entropy

Occupancy entropy was computed as the Shannon entropy of the empirical state distribution within a scan:

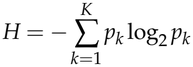

where *p*_*k*_ is the proportion of windows assigned to state *k* (across all *K* clusters). To avoid undefined values when *p*_*k*_= 0, a small constant *ε* was added in implementation (i.e., *p*_*k*_← *p*_*k*_+ *ε*). Higher entropy indicates more evenly distributed state occupancy (i.e., greater dynamical complexity).

### 4.11 Statistical analysis

Unless otherwise stated, statistical analyses were performed in MATLAB R2021b. For selected metrics, we fit linear mixed-effects models, as applied in Siegel et al. (2024), of the form:

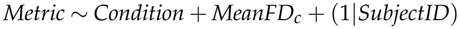

where Condition contrasts drug conditions against the relevant control condition (e.g., psilocybin vs. methylphenidate for the principal acute contrast), and *MeanFD*_*c*_ is mean-centered framewise displacement (motion covariate). Random intercepts were included for subject to account for repeated measures. Because the principal psilocybin-versus-methylphenidate contrast was based on seven participants, we additionally assessed its robustness using participant-specific random slopes, participant-level paired contrasts, and exact permutation testing (Supplementary Note 3; Supplementary Tables 3 and 4).

For network-resolved geometry, network-to-global distance and mean inter-network distance were each modelled as Metric ∼ Condition × Network + MeanFDc + (1|SubjectID). F-tests for Condition and for the Condition × Network interaction, and single contrasts such as After versus Baseline, were derived from these models.

Unless otherwise stated, p values are two-sided and uncorrected; where a correction was applied (Benjamini–Hochberg false discovery rate, q = 0.05, or Holm), this is stated in the relevant analysis.

The Scale × Condition interaction for NGSC was tested as a within-participant difference-in-differences: for each participant, the psilocybin − placebo change in vertex-scale NGSC minus the corresponding change in ROI-scale NGSC was tested against zero (one-sample t-test, n = 7). Global–local coupling was assessed by correlating participant-level change scores (psilocybin − placebo) in manifold dimensionality and vertex-scale NGSC (Pearson, n = 7). For individual network pairs, participant-mean Procrustes distances were differenced (psilocybin − placebo) and summarized as d_z with paired t-tests (n = 7). In the DMT and LSD cohorts, metrics were averaged within participant and condition and compared with paired t-tests (DMT, n = 20; LSD, n = 15, run 3 only), using the same dimensionality pipeline as for psilocybin with a kernel bandwidth fixed across conditions (ε = 70 for DMT and 85 for LSD). Cross-cohort differences in effect size were tested by converting each d_z to r = d_z/√(d_z^2^ + 4), applying Fisher’s z-transformation, and computing z = (atanh r_1_ − atanh r_2_)/√(1/(n_1_ − 3) + 1/(n_2_ − 3)), an approximation for paired designs, with Holm adjustment across the 12 comparisons (four metrics × three cohort pairs).

## Data availability

The psilocybin and methylphenidate fMRI data analysed in this study are available from OpenNeuro (accession ds006072, version 1.0.5; CC0 licence; https://doi.org/10.18112/openneuro.ds006072.v1.0.5). The LSD data are available from OpenNeuro (accession ds003059, version 1.0.0; CC0 licence; https://doi.org/10.18112/openneuro.ds003059.v1.0.0). The DMT data are from Timmermann et al. (2023) and are available at https://github.com/timmer500/DMT_Imaging. The derived measures underlying the figures are available from the corresponding author on request.

## Code availability

All code used for time-series extraction and analysis is available at https://github.com/zxKyouma/Psymanifold. The code is released under the MIT licence. Statistical analyses used MATLAB R2021b; the sensitivity analyses in Supplementary Note 3 used Python 3.11 (statsmodels 0.14.6, SciPy).

## Acknowledgements

We thank the participants and investigators of the original psilocybin, LSD and DMT studies for making their data openly available. This research was supported by Monash eResearch capabilities, including M3.

## Funding

The authors received no specific funding for this work.

## Author contributions

Z.X.B.L. conceptualised the study, developed the methodology and software, performed the formal analysis, curated the data, produced the visualisations and wrote the original draft. M.L. and B.S. supervised the work. All authors reviewed and edited the manuscript and approved the submitted version.

## Competing interests

P.L. has received research funding from Incannex Healthcare Ltd, the Multidisciplinary Association for Psychedelic Studies and Beckley Psytech, and is on the Scientific Advisory Board of the MIND Foundation, Germany. The remaining authors declare no competing interests.

## Notes

https://github.com/zxKyouma/Psymanifold

