## Supplementary Information for "Multiscale reorganization of functional brain geometry and dynamics under psilocybin"

### Supplementary Note 1. Sensitivity of Primary Metrics to Global Signal Regression

Several of the reported effects concern whole-brain or global signal. Because the amplitude of the global signal is itself altered under psychedelics, we repeated the primary analyses after global signal regression (GSR) to distinguish global-signal-dependent from global-signal-invariant effects. GSR was applied by regressing the per-frame mean signal (mean across grayordinates for vertex metrics, mean across ROIs for ROI/parcel metrics) out of each series prior to recomputing the metric. All other preprocessing was identical.

***Supplementary Table 1. Psilocybin vs placebo, without and with GSR***

| Metric | Scale | noGSR | GSR |
| --- | --- | --- | --- |
| Manifold effective dimensionality (MED) | Global | $t = -4.68$, $p = 9.4 \times 10^{-6}$ | $t = -1.34$, $p = 0.18$ |
| NGSC | ROI | $t = -2.53$, $p = 0.013$ | $t = +3.55$, $p = 5.9 \times 10^{-4}$ |
| NGSC (vs placebo) | Vertex | $t = +1.05$, $p = 0.297$ | $t = +3.91$, $p = 1.7 \times 10^{-4}$ |
| Within-network FC | Global | $t = +6.66$, $p = 1.8 \times 10^{-9}$ | $t = -3.40$, $p = 1.0 \times 10^{-3}$ |
| Between-network FC | Global | $t = +6.62$, $p = 2.1 \times 10^{-9}$ | $t = -3.42$, $p = 9.2 \times 10^{-4}$ |
| Global-local coupling ($r$, $n = 7$) | Global × local | $r = -0.79$, $p = 0.033$ | $r = -0.47$, $p = 0.29$ |
| Occupancy entropy of state distribution | Dynamics | $t = -3.59$, $p = 5.3 \times 10^{-4}$ | $t = -0.37$, $p = 0.71$ |

**Interpretation.** The effects separate largely by scale. The *local* (vertex-scale) complexity increase is global-signal-invariant (it is preserved and strengthened under GSR, reaching significance against placebo) indicating that it is independent of, and partly masked by, the shared global signal. The *global*-scale effects (effective dimensionality, ROI-scale complexity, mean connectivity, global–local coupling, and occupancy entropy) are global-signal-dependent, and ROI-scale complexity and mean connectivity reversed in direction under GSR. We therefore interpret the global simplification as dependent on a global signal whose amplitude is itself altered under psilocybin, whereas the local complexity increase is intrinsic. State-dynamics values under GSR come from a separate recomputation of the state analysis, which reproduced the occupancy-entropy effect without GSR ($t(95) = -3.23$) but not the transition-rate effect; transition rate is therefore not reported under GSR.

**Afterglow.** At 3 weeks (“After” vs baseline), the residual ROI-scale complexity rebound attenuated to trend level under GSR (noGSR: $t = 2.73$, $p = 0.008$; GSR: $t = 1.73$, $p = 0.089$). Thus, the effect weakened but did not reverse under removal of the global signal.

### Supplementary Note 2. Sensitivity of Cross-Drug Primary Metrics to Global Signal Regression

The primary ROI-scale metrics in the independent DMT and LSD cohorts were recomputed after GSR as described in the Methods.

***Supplementary Table 2. Effective dimensionality and NGSC in the DMT and LSD cohorts, without and with GSR (placebo → drug, paired).***

| Metric | Cohort | Without GSR | With GSR |
| --- | --- | --- | --- |
| Effective dimensionality | DMT | $t(19) = -5.32$, $p < 10^{-4}$ | $t(19) = -0.58$, $p = 0.57$ |
| Effective dimensionality | LSD | $t(14) = -0.38$, $p = 0.71$ | $t(14) = -0.41$, $p = 0.69$ |
| NGSC (ROI) | DMT | $t(19) = -1.66$, $p = 0.11$ | $t(19) = +3.37$, $p = 0.003$ |
| NGSC (ROI) | LSD | $t(14) = 2.84$, $p = 0.013$ | $t(14) = 3.47$, $p = 0.0038$ |

The two metrics showed contrasting sensitivity to GSR. The DMT effective-dimensionality contraction was abolished by GSR ($t(19) = -0.58$, $p = 0.57$), whereas dimensionality remained unchanged in LSD under both preprocessing schemes. Thus, where the dimensional contraction was observed, it was global-signal-dependent. In contrast, the ROI-scale complexity increase strengthened under GSR in LSD ($t(14) = 3.47$, $p = 0.0038$) and emerged as a significant increase in DMT ($t(19) = 3.37$, $p = 0.003$). This mirrors psilocybin, where both vertex- and ROI-scale complexity increased after GSR (Supplementary Note 1). Across the three psychedelics, increased ROI-scale signal complexity was therefore preserved or enhanced after removal of the global signal, whereas reduced trajectory dimensionality was global-signal-dependent.

### Supplementary Note 3. Sensitivity of condition contrasts to model specification

The primary condition contrasts in the main text were estimated with linear mixed-effects models of the form used by Siegel et al. (2024) in the original report of this dataset (Methods 4.11): repeated resting-state observations from each participant are modelled jointly, condition and mean framewise displacement are fixed effects, and participant-specific random intercepts absorb stable between-participant differences. We retained this specification so that the geometric and dynamical metrics reported here could be compared directly with the published functional-connectivity effects. However, because the model pools sessions across all conditions, its degrees of freedom reflect the total number of scans rather than the seven participants who contribute to the acute drug contrast, and a random-intercept-only model assumes that the drug effect is the same in every participant. The analyses below relax these assumptions and are therefore presented as sensitivity analyses: rather than replacing the primary estimates, they test whether the direction and significance of each principal effect hold when inference rests on the seven participant-level drug effects.

We therefore performed three complementary sensitivity analyses of the acute psilocybin-versus-methylphenidate contrast, which is ultimately informed by seven within-participant drug comparisons.

First, we fitted linear mixed-effects models allowing the effect of Condition to vary between participants:

*Metric ~ Condition + MeanFD_c + (1 + Condition | SubjectID).*

These models were evaluated both using the full condition factor and after restricting the analysis to the psilocybin and methylphenidate observations entering the acute drug contrast. Because only one observation per participant was available for each acute drug condition, the random-slope variance was weakly identified and several models either failed to converge or produced boundary estimates. These cases are reported explicitly rather than interpreted as reliable coefficient estimates.

Second, we calculated the psilocybin-minus-methylphenidate difference separately for each participant and metric. These seven participant-level differences were analysed using paired *t*-tests ($df = 6$), thereby basing inference directly on the number of independent participants rather than the number of repeated scans. Individual differences are reported to show the consistency and between-participant variability of each effect.

Finally, we performed exact sign-flip permutation tests on the seven participant-level differences by enumerating all $2^7 = 128$ possible sign assignments. For $n = 7$, the smallest attainable two-sided exact *p*-value is $2/128 = 0.0156$.

Results from these complementary specifications are reported in Supplementary Tables 3 and 4. The sensitivity analyses were implemented in Python 3.11 using statsmodels 0.14.6 and SciPy.

***Supplementary Table 3. Sensitivity of the psilocybin-versus-methylphenidate contrast to model specification.*** *For each of the nine primary metrics, participant-level effect size (dz), results from the primary random-intercept model, the two-condition random-slope model, the participant-level paired t-test, and an exact sign-flip permutation test are reported.*

| Metric | $d_z$ | Primary model t(95) | Primary model p | Random-slope t(6) | Random-slope p | Paired t(6) | Paired p | Exact permutation p |
| --- | --- | --- | --- | --- | --- | --- | --- | --- |
| MED | -1.03 | -4.68 | $9.4 \times 10^{-6}$ | -2.56 | 0.043 | -2.73 | 0.034 | 0.047 |
| NGSC (ROI) | -0.72 | -2.53 | 0.013 | -2.09 | 0.081 | -1.90 | 0.106 | 0.109 |
| NGSC (vertex) | +0.32 | 1.05 | 0.297 | 0.85 | 0.425 | 0.85 | 0.429 | 0.438 |
| FC within-network | +1.62 | 6.66 | $1.8 \times 10^{-9}$ | 4.40 | 0.005 | 4.29 | 0.005 | 0.031 |
| FC between-network | +1.53 | 6.62 | $2.1 \times 10^{-9}$ | 4.18 | 0.006 | 4.05 | 0.007 | 0.031 |
| LEiDA transition rate | -0.91 | -3.57 | $5.6 \times 10^{-4}$ | -2.31 | 0.061 | -2.41 | 0.053 | 0.078 |
| LEiDA occupancy entropy | -0.77 | -3.59 | $5.3 \times 10^{-4}$ | -1.84 | 0.115 | -2.04 | 0.087 | 0.078 |
| Modularity (Q) | -0.32 | -1.15 | 0.25 | -0.68 | 0.523 | -0.86 | 0.425 | 0.531 |
| Participation coefficient | -0.39 | -0.94 | 0.35 | -0.72 | 0.497 | -1.03 | 0.342 | 0.344 |

***Supplementary Table 4. Participant-level psilocybin-minus-methylphenidate differences.*** *Individual condition contrasts are shown for each of the nine primary metrics across the seven participants, illustrating the consistency and between-participant variability of the observed effects. Group-level effect sizes and inferential statistics are reported in Supplementary Table 3.*

| Metric | Participant 1 | Participant 2 | Participant 3 | Participant 4 | Participant 5 | Participant 6 | Participant 7 |
| --- | --- | --- | --- | --- | --- | --- | --- |
| MED | -0.282 | -2.374 | +0.623 | -4.984 | -0.791 | -2.982 | -4.034 |
| NGSC (ROI) | -0.062 | -0.133 | +0.005 | -0.002 | -0.053 | +0.009 | -0.020 |
| NGSC (vertex) | -0.025 | -0.016 | -0.003 | +0.054 | -0.017 | +0.051 | +0.033 |
| FC within-network | +0.136 | +0.202 | -0.010 | +0.108 | +0.090 | +0.080 | +0.126 |
| FC between-network | +0.133 | +0.221 | -0.016 | +0.111 | +0.091 | +0.084 | +0.134 |
| LEiDA transition rate | -0.005 | -0.225 | +0.060 | -0.204 | -0.039 | -0.097 | -0.204 |
| LEiDA occupancy entropy | -0.107 | -0.003 | +0.098 | -0.728 | -0.086 | -0.352 | -0.331 |
| Modularity (Q) | -0.007 | -0.179 | +0.064 | 0.000 | -0.044 | -0.004 | -0.001 |
| Participation coefficient | -0.078 | -0.208 | +0.192 | +0.004 | -0.148 | -0.085 | -0.028 |

***Supplementary Table 5.*** *Design of the three cohorts. Values are from the original reports (Siegel et al., 2024; Carhart-Harris et al., 2016, including its Supplementary Information; Timmermann et al., 2023); psilocybin age and sex are from the OpenNeuro dataset description (ds006072).*

| | **Psilocybin (primary cohort)** | **LSD (replication)** | **DMT (replication)** |
| --- | --- | --- | --- |
| Source study | Siegel et al. (2024) | Carhart-Harris et al. (2016) | Timmermann et al. (2023) |
| Data | OpenNeuro ds006072, version 1.0.5 | OpenNeuro ds003059, version 1.0.0 | github.com/timmer500/DMT_Imaging |
| Participants analysed | 7 (3 female); mean age 34.1 ± 9.8 years | 15 of 20 enrolled (4 female); mean age 30.5 ± 8.0 years | 20 (7 female); mean age 33.5 ± 7.9 years |
| Drug and dose | Psilocybin 25 mg, oral | LSD 75 µg, intravenous | DMT fumarate 20 mg, intravenous |

| | | | |
|---|---|---|---|
| Control | Methylphenidate 40 mg, oral (active control) | Saline placebo, intravenous | Saline placebo, intravenous |
| Design | Randomised crossover; precision functional mapping | Single-blind, balanced order; sessions at least 14 days apart | Within-subject, counterbalanced, pseudo-randomised |
| Sessions per participant | 11 to 19 (101 scans analysed): baseline, acute drug 1, between, acute drug 2, after | 2 (LSD, placebo) | 2 (DMT, placebo) |
| Scan timing | 60 to 180 min after dosing | From about 70 min after dosing | Continuous 28 min run; injection at minute 8 |
| Scanner | Siemens Prisma | 3T GE HDx | 3T Siemens Magnetom Verio |
| Acquisition | Multi-echo EPI, TR = 1,761 ms, five echoes, 2 mm voxels | TR = 2,000 ms, TE = 35 ms, 3.4 mm voxels | TR = 2,000 ms, TE = 30 ms, 3 mm voxels |
| Rest condition | Eyes open, fixation crosshair | Eyes closed | Eyes closed (eye mask) |
| Data used here | All resting-state runs, surface time series | Third resting-state run of each session | Full 840-volume run |
